# Distinct temporal trajectories of default mode network dynamics over the course of cognitive task performance

**DOI:** 10.64898/2026.12.18.775127

**Authors:** Olivier Burta, Diego Vidaurre, Chetan Gohil, Mark Woolrich, Guy Nagels, Jeroen Van Schependom

## Abstract

Cognitive performance evolves over the course of task execution. Recent time-resolved modelling approaches can identify transient large-scale brain networks involved in cognition, yet the resulting network dynamics are typically summarised across time or trials, obscuring their temporal evolution during task performance. We applied time-delay embedded Dynamic Network Modes (TDE-DyNeMo) to magnetoencephalographic data from 37 participants performing an information processing speed task, and characterised both slow session-level trends and fast trial-level fluctuations in network activity. We identified a posterior network resembling the posterior default mode network (pDMN), characterised by broadband oscillatory suppression, whose expression gradually decreased over the course of the task. Higher trial-level occupancy of this network was associated with slower reaction times, particularly early in the paradigm and during non-match trials, while this network–behaviour association weakened as the task progressed. In contrast, the anterior DMN showed comparatively stable expression and behavioural relevance throughout the task. Together, these findings show that default mode network dynamics evolve during cognitive task performance, with anterior and posterior DMN components following distinct temporal patterns.

## Introduction

Human cognition unfolds across multiple timescales. At the trait level, cognitive abilities show relative stability over weeks, months, or years in healthy individuals.^1–3^ At the state level, however, performance within a single task fluctuates from trial to trial and from moment to moment.^4–6^ Such variability may reflect rapid adjustments to changing task demands^7,8^, as well as slower changes in attention, engagement, vigilance, or fatigue.^9^ Because these processes depend on coordinated interactions among large-scale brain networks^10,11^, time-resolved neurophysiological measures provide a means to study cognition as a dynamic process, capturing both fast transient network events and slower shifts in brain state.

Hidden Markov Models (HMMs) and, more recently, Dynamic Network Modes (DyNeMo), are well-established data-driven approaches for characterising transient patterns of large-scale brain network activity.^12,13^ When applied to high-temporal-resolution electroencephalography (EEG) or magnetoencephalography (MEG) data, these models can uncover the activation of recurring functional networks along with their sub-second dynamics. In resting-state recordings, these dynamics have primarily been characterised using global measures such as fractional occupancy and mean lifetime, which condense temporal fluctuations across an entire recording into summary measures.^12,14–17^ During cognitive task performance, network dynamics are typically examined by averaging time courses across trials relative to stimulus onset, yielding evoked network responses analogous to classical event-related potentials (ERPs).^16,18–20^ Although these approaches can reveal task-related changes in network dynamics, they mainly capture patterns that are consistent across trials. Consequently, gradual or trial-dependent changes in large-scale network activity that emerge during task performance may remain undetected.

Examining such temporal evolution at the network level is particularly relevant, given that behavioural performance and cognitive state evolve over the course of a typical paradigm. For example, sustained attention gradually declines during a task, reflecting reductions in vigilance^21,22^ and increases in temporal variability of cortical responses measured with EEG.^23^ On much shorter timescales, reaction times (RTs) vary substantially from trial to trial within the same subject and task, a well-documented characteristic of human behaviour.^24–26^ These behavioural changes correlate with brain activity across modalities, including trial-by-trial BOLD activation in different brain regions tracking RT.^27^ Furthermore, recent work by van Es et al. demonstrated that large-scale networks exhibit cyclical re-occurrence on sub-second timescales, and that the phase of this cycle predicts RT.^28^ However, it remains poorly understood how the overall engagement of these networks evolves over a sustained duration. Specifically, it is unclear how slow, session-level shifts in transient network occupancy relate to trial-level fluctuations in cognitive performance.

In this paper, we use time-delay embedded Dynamic Network Modes (TDE-DyNeMo) to extract ongoing large-scale network activity from task-MEG data. Thirty-seven healthy individuals performed an information processing speed task, the Symbol Digit Modalities Test (SDMT). TDE-DyNeMo infers spectrally defined functional networks, referred to as modes, and expresses their activity as a continuous, millisecond-resolved mixture. Each mode is associated with a time-varying weight at every time point, reflecting its instantaneous contribution to the observed MEG data. In contrast to our previous ERP-based analysis^29^, we do not average across trials, but instead characterise slow session-level trends, as well as fast trial-level fluctuations in network occupancy. We hypothesise that the evolution of reaction times across task progression is paralleled by changes in the temporal expression of large-scale network dynamics.

## Methods

### 2.1 Dataset and participants

This study included 37 healthy subjects with no history of neurologic or psychiatric conditions that could affect cognition. The cohort comprised 22 females and 15 males, with a mean (± SD) age of 47 ± 11 years and 15 ± 2 years of education. On the MEG recording day, participants completed the Brief International Cognitive Assessment in MS (BICAMS)^30^. This neuropsychological test battery contains the Symbol Digit Modalities Test (SDMT)^31^, and Dutch versions of both the California Verbal Learning Test (CVLT-II)^32^ and the Brief Visuospatial Memory Test (BVMT)^33^. Fatigue was assessed using the Fatigue Scale for Motor and Cognitive Functions (FSMC).^34^ All participants signed an informed consent form, and ethical approval for data collection was provided by the ethical committees of the National MS Center Melsbroek (2015-02-12) and the University Hospital Brussels (Commissie Medische Ethiek UZ Brussel, B.U.N. 143201423263, 2015/11). Retrospective data analysis received ethical approval from the ethical committee of the University Hospital Brussels (B.U.N. 1432025000017, 2025/02).

### 2.2 A digital SDMT paradigm

The cognitive task used in this study was a computerised Symbol Digit Modalities Test (SDMT), as described in our previous work^29^. On each trial, participants determined whether a presented symbol–digit pair matched an entry from the key (i.e., nine correct symbol–digit combinations) and indicated their response via a button press (Match/Non-match). The full paradigm consisted of 128 trials, split between 61 Match and 67 Non-match trials. Figure 1 shows the workflow of the task. All participants were presented with an identical stimulus sequence and key; the latter remained fixed throughout the entire task. After each response, a fixed 2.42 s interstimulus interval preceded the next stimulus. Despite this fixed task structure, our SDMT paradigm is largely response-paced: participants determined the pace of each trial (maximum allowed response window of 6 s) and were instructed to respond as quickly as possible while minimising mistakes. Consequently, the overall session duration differed between participants, with a median of 8.5 minutes (IQR 8.1−8.8 minutes) to complete 128 trials.

**Figure 1.**
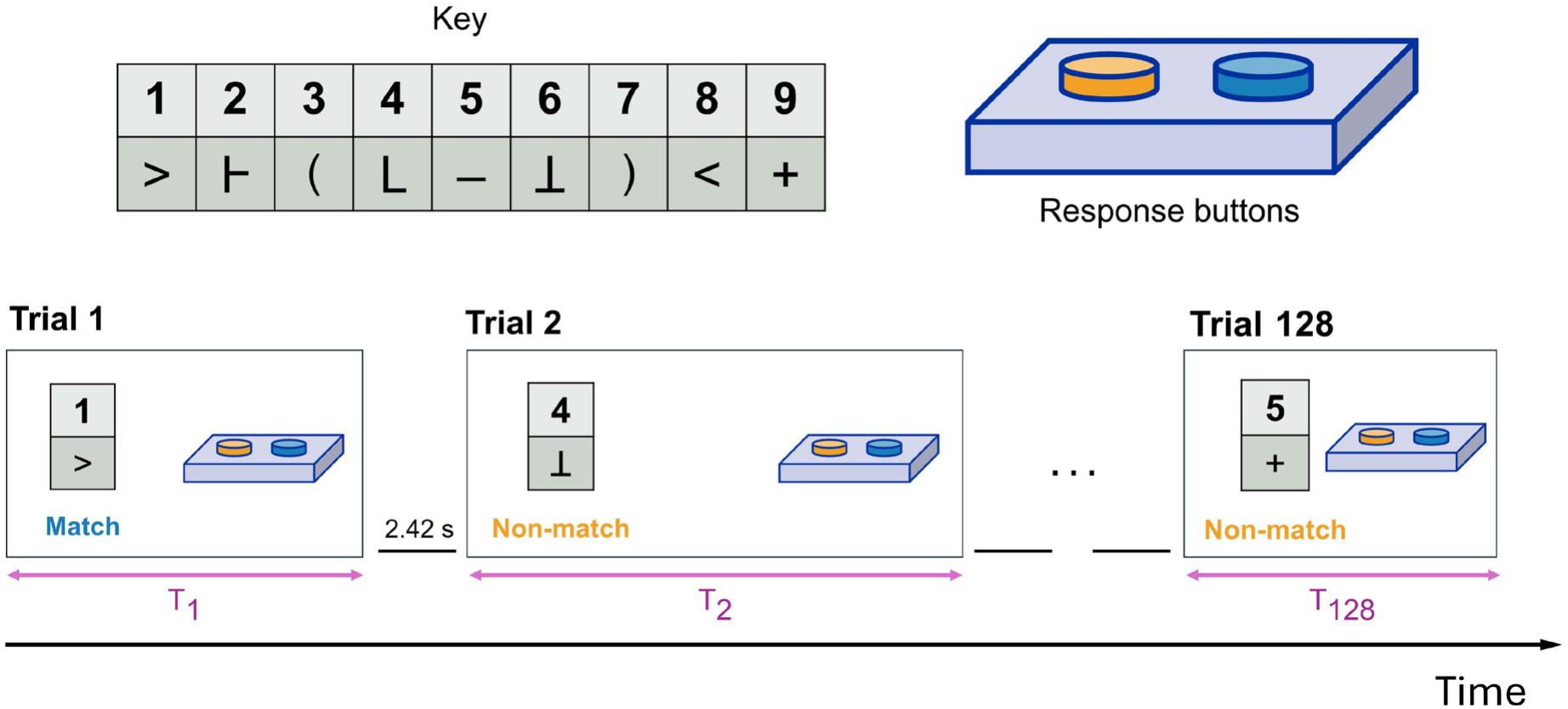
Graphical overview of the computerised SDMT workflow. During this information processing speed task, participants are shown symbol–digit pairs and must decide for each pair whether it corresponds to an entry in the key. Each trial ends when the response button is pressed, immediately followed by a 2.42 s interval before the next stimulus appears. This figure shows a response-paced sequence for a single participant, illustrating that individual trial durations (e.g., *T*_1_, *T*_2_,…) vary depending on the participant’s response speed.

**Figure 2.**
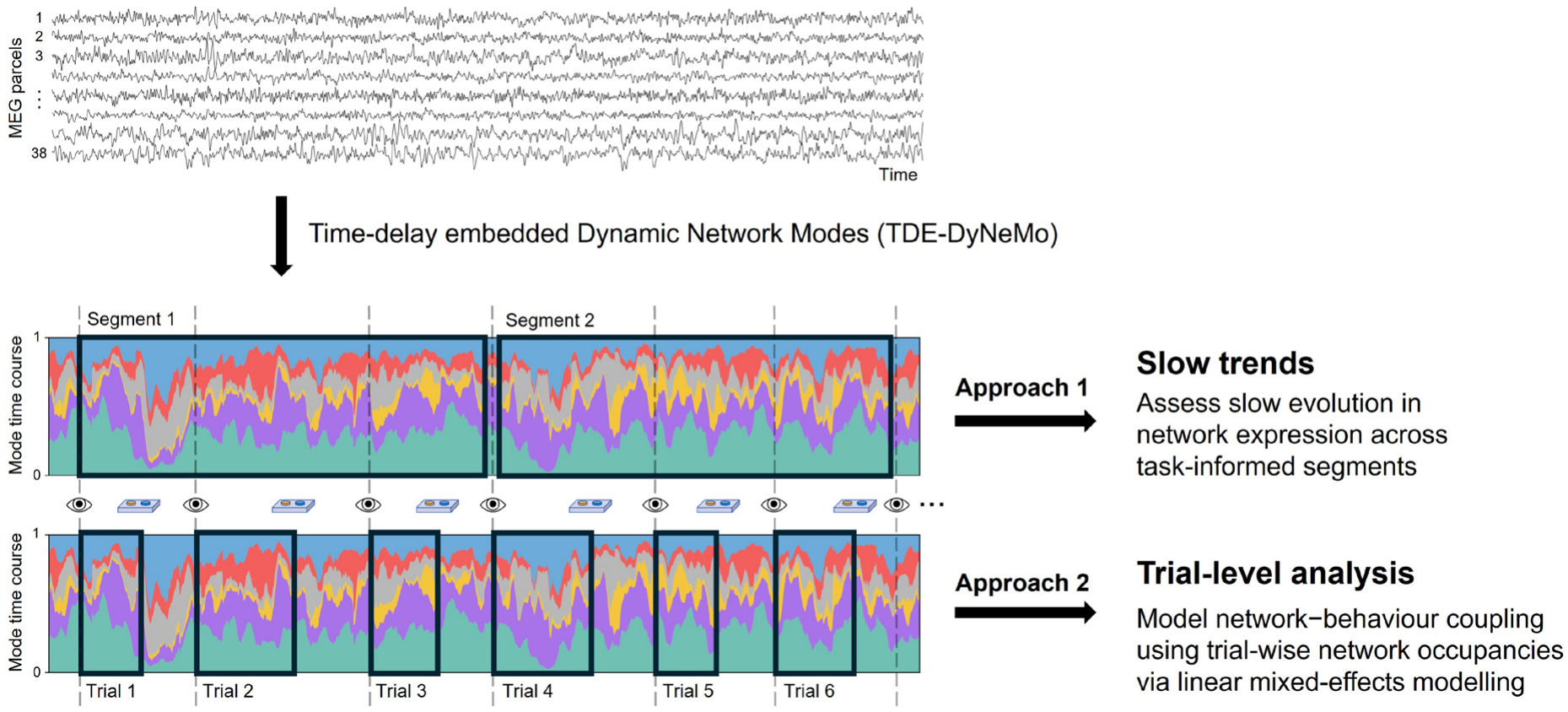
Approaches to analysing large-scale network activation during a task across multiple timescales. Starting from processed MEG data (after source-reconstruction and parcellation), TDE-DyNeMo was used to infer functional networks alongside their activation time courses. An example DyNeMo time course, with each network represented by a different color and contributions summing to 1 at each time point. Model inference was blind to task information, including stimulus timing, which is considered in the following analyses. **Approach 1. Slow trends.** The DyNeMo time course is split into segments, each containing a fixed number of trials (*N* = 3 in this visual example) and their inter-trial periods. Segment activity is summarised using a metric (e.g., mean), and the evolution of this metric across the paradigm is assessed. **Approach 2. Trial-level analysis.** Here, all trials are used together to model whether trial-level network activation predicts reaction times (RTs) and how this is influenced by task progression. Each trial is summarised by its network occupancy, computed as the mean activation between stimulus onset and button response, yielding one value per network. A linear mixed-effects (LME) model captures the repeated-measures structure (i.e., trials within subjects), including all subjects and networks in a single framework.

Task performance was quantified using two behavioural measures: reaction time (RT) and response accuracy (i.e., correct/incorrect). RT was defined as the latency between stimulus onset and the first recorded button press, with the stimulus onset timing determined using a photodiode mounted on the projector screen. After inspection, some trials contained missing responses, defined as the absence of a button press within the maximum response window of 6s. This occurred in 4 subjects and affected 1.56 ± 1.10% of their trials. To preserve the temporal ordering of trials across participants, missing RT values were annotated, and all trials (including those with incorrect responses) were retained for trial-wise analyses.

### 2.3 Data acquisition and processing

#### 2.3.1 MEG and MRI data

MEG data for the first 8 healthy subjects was collected using the Elekta Neuromag Vectorview system in the Laboratoire de Cartographie Fonctionelle du Cerveau in Erasme Hospital (Brussels, Belgium). The remaining 29 subjects were scanned with the upgraded Elekta Neuromag Triux system. During task execution, both scanners sampled the MEG signals at 1000 Hz with a sensor layout of 102 triplets, each consisting of one magnetometer and two gradiometers (planar and axial). Head position was continuously tracked throughout the recording using Head Position Indicator (HPI) coils. The positions of the HPI coils, three anatomical fiducials, and head shape were digitised using a three-dimensional electromagnetic tracker (Polhemus). Additional electro-oculography (EOG) and electrocardiography (ECG) channels captured eye movements and cardiac activity, respectively.

Structural MRI scans were acquired on a 3T Philips MR system using a T1-weighted sequence (TR = 4.93 ms, FA 8°, 230 x 230 mm² FOV, 310 sagittal slices), yielding an isotropic voxel resolution of 0.53 mm. MRI acquisition was always performed after the MEG recording (medial delay of 5 days).

#### 2.3.2 Processing pipeline

MEG data was processed using the OSL Electrophysiological Data Analysis Toolbox (osl-ephys, OHBA Analysis Group, University of Oxford, UK).^35^ Preprocessing involved downsampling to 250 Hz, followed by bandpass and notch filtering, and automatic artefact rejection using ICA to remove ocular and cardiac components. Noisy data segments and bad channels were annotated and taken into account during downstream analyses. Next, a Linearly Constrained Minimum Variance (LCMV) beamformer was used to project sensor MEG data to source space, which was subsequently parcellated into 38 cortical regions. To reduce magnetic field leakage, symmetric orthogonalisation was applied, followed by sign-flipping to address dipole sign ambiguity before group-level analysis. Further details regarding these processing steps are provided in the Supplementary Materials, Section 1.

### 2.4 Dynamic Network Modes

Dynamic Network Modes (DyNeMo) provides a principled framework for modelling the temporal evolution of large-scale brain network activity.^13^ Here, parcel-level MEG timeseries are expressed as a smoothly varying mixture of network modes whose contributions evolve at millisecond resolution. Model parameters and the modes’ time-varying mixing coefficients are learned using amortised variational Bayesian inference.^19^ All DyNeMo analyses were performed using the Python implementation from the OSL Dynamics Toolbox^36^.

Before DyNeMo training, the parcelled MEG time series were time-delay embedded (TDE) using 15 lags (−7 to +7), corresponding to 60 ms windows.^14^ This was followed by dimensionality reduction through principal component analysis (PCA). A total of 114 principal components were retained, accounting for more than 70% of the variance in the TDE matrix.^19^ These preprocessing steps enable TDE-DyNeMo to learn functional brain networks characterised by their oscillatory dynamics and patterns of functional connectivity, which are captured in the covariance matrices of the mode-specific multivariate Gaussian observation models. Previously labelled low-quality time segments were excluded from the training phase. Once trained, the model provided time-varying mixing coefficients for each mode. These were subsequently scaled by the trace of each mode’s covariance matrix and renormalised to sum to one at each time point, yielding the inferred mode time courses.

Regarding the number of modes inferred from the MEG data, we extracted six modes, as in our previous work.^29^ To assess the stability of the DyNeMo inference, 100 models were trained from scratch with the same hyperparameters. These were divided into four sets of 25 runs, and the model with the lowest free energy^13^ in each set was retained, leading to four models for further evaluation. DyNeMo networks were matched across the four best models using Frobenius distances between the trace-normalised covariance matrices, with optimal one-to-one assignments obtained via the Hungarian algorithm.^37,38^ An additional similarity analysis comparing the inferred mode time courses across matched modes from different runs is reported in the Supplementary Materials (Section 2, Figure S2).

### 2.5 Static post-hoc analyses

#### 2.5.1 Task-locked activation averaged across trials

Traditionally, inferred network time courses can be epoched and averaged across trials to reveal patterns of task-evoked network responses. Similar to our previous work^29^, each trial was epoched between [-500, 3000] ms relative to stimulus onset, and the resulting epochs were averaged across trials of the same stimulus type (Match or Non-match) for each subject. To account for baseline differences between modes, the data were baseline-corrected by subtracting, for each subject and mode separately, the mean activity during the pre-stimulus interval. These condition-specific subject averages were subsequently entered into a second-level general linear model (GLM) to estimate overall task-related network activation. Modulation of these activation profiles relative to baseline (i.e., deviations from zero) was assessed at each time point using a maximum t-statistic permutation test (*N* = 10 000), controlling for multiple comparisons across time points and modes.

#### 2.5.2 Spatio-spectral mode properties

Spectral properties of DyNeMo networks were estimated using the GLM-spectrum method.^39^ In this approach, time-segmented power spectra are regressed onto the normalised mode time courses, such that the resulting regression coefficients at each MEG channel and frequency bin quantify the spectral contribution of each mode. An intercept term represents the static power spectral density (PSD) shared across modes, whereas the remaining regressors capture mode-specific deviations from this baseline.

PSDs were computed over a wideband frequency range of (1−45) Hz. For each subject, mode-specific PSDs were integrated across all frequencies to obtain spatial PSD maps, which were later averaged across subjects to obtain group-level maps. To visualise the spatial maps, we applied mode-wise z-scoring (across parcels), emphasising the relative spatial topography within each mode.

In addition to spatial power maps, the GLM-spectrum framework also provides functional connectivity (FC) maps, as described by Gohil et al.^13^. We report coherence networks for each mode, retaining only the top 3% connections across all parcel pairs.

### 2.6 Time-evolution analyses

#### 2.6.1 Reaction time evolution

To assess how task performance evolved over the course of the paradigm, reaction times (RTs) were extracted for each trial and subject. RTs were modelled as a function of trial number separately for each subject using linear regression, and group-level effects were assessed by testing whether slope values significantly differed from zero using a Wilcoxon signed-rank test. To reduce sensitivity to extreme RT values, we repeated the above analysis using robust regression with a Huber loss function.^40^ Lastly, because all subjects were presented with the same stimulus sequence, RTs were averaged across subjects for each trial to obtain a group-level trajectory. A linear model was then fitted to visualise the overall trend across the task.

#### 2.6.2 Slow trends

First, we quantified slow changes in network expression over the course of the task. Given the response-paced nature of the paradigm, we opted for a trial-informed segmentation approach, in which each subject’s DyNeMo activation time course was divided into consecutive time segments spanning a fixed number of SDMT trials (*N* = 5). For each segment, we then computed summary metrics of network expression (e.g., mean activation, kurtosis). This procedure was repeated for all segments, DyNeMo networks, and subjects. To characterise group-level temporal trends, segment-wise averages across subjects were computed for each mode, enabling the assessment of systematic changes in network expression across task progression. Group-level effects were assessed by estimating linear trends, with resulting *p*-values corrected for multiple comparisons across modes using false discovery rate (FDR, Benjamini-Hochberg). We repeated the above analysis after excluding the first 25 SDMT trials to ensure that early-task transients did not drive the observed results. In addition, we performed a sensitivity analysis to assess whether the results were robust to different choices of *N* (i.e., the number of SDMT trials per segment).

#### 2.6.3 Trial-level coupling with behaviour

In our second approach using DyNeMo time courses, we considered trial-level data to investigate the coupling between network expression and reaction times (RTs). For each trial, we extracted the RT and the mean DyNeMo activity of each network over the stimulus-to-response interval, hereafter termed network occupancy. This measure is analogous to fractional occupancy in HMM analyses, but retains a continuous nature rather than representing discrete state occupancy. Each trial was then represented as a single point plotting RT against network occupancy, with both values averaged across subjects. For each DyNeMo network separately, we quantified the group-level association between network occupancy and RT using Pearson correlation, while correcting *p*-values for multiple comparisons across networks via FDR (Benjamini-Hochberg procedure).

Next, a linear mixed-effects (LME) model was applied to test whether trial-level network occupancy predicts RTs. This hierarchical framework models the repeated-measures structure of the data, with trials nested within subjects, while allowing effects to be estimated simultaneously across subjects and networks. Given the compositional constraint of DyNeMo mixing coefficients (sum-to-one), including an intercept (*β*_0_) would induce perfect multicollinearity. The model was therefore fitted without an intercept, allowing all six DyNeMo networks to be included while respecting the linear dependence structure. The LME model is specified in Equation (1):

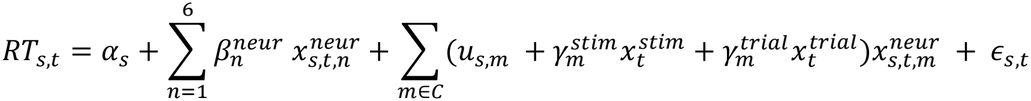

where *RT_s_*_,*t*_ is the reaction time (RT) of subject *s* on trial *t*. RTs were log-transformed to reduce right-skewness and subsequently z-scored across all subjects and trials. *α_s_* denotes the subject-specific random intercept, capturing baseline differences in RT across subjects. *x^neur^_s,t,n_* is the network occupancy of network *n* for subject *s* during trial *t*, computed as the mean activation between stimulus onset and button press. The corresponding fixed effect *β^neur^_n_* quantifies the association between the occupancy of network *n* and RT.

For the inferred cognitive networks denoted by *C*, comprising the posterior network and anterior default mode network (aDMN), we modelled additional subject-specific and task-related effects. Specifically, we included subject-specific random slopes *u_s_*_,*m*_, allowing the effect of network occupancy on RT (i.e., *β^neur^_n_*) to vary across subjects. Restricting random slopes to these cognitive networks only was motivated by their hypothesised role in task-related cognitive processing while maintaining a tractable covariance structure given the moderate sample size. In addition, two interaction terms were included for each cognitive network to assess modulation of the network occupancy–RT association by different task variables. First, *γ^stim^_m_* captures whether the relationship between network occupancy and RT differs depending on the stimulus type, encoded by *x^stim^_t_* (Match = 1, Non-match = 0). Second, *γ^trial^_m_* tests whether the effect of network occupancy on RT changes as a function of trial progression *x_t_^trial^*.

To assess whether restricting the interaction terms to the cognitive networks affected model fit, we additionally specified a full interaction model (Supplementary Materials Section 6, Table S3), extending the stimulus- and trial-related interaction terms to all six DyNeMo networks. LME models were fitted using maximum likelihood (ML) with the Python package statsmodels.^41^

Finally, we extracted subject-specific random-effect estimates from the LME model and correlated them with neuropsychological test scores across multiple cognitive domains. Random effects comprised *α_s_*, *u_s_*_,*p*_ and *u_s_*_,*aDMN*_, and the cognitive measures included the SDMT, CVLT-II, BVMT, and FSMC. Associations were quantified using Spearman’s rank correlation coefficient, with statistical significance assessed via permutation testing (*N* = 10 000). As this analysis was exploratory, no correction for multiple comparisons was applied (*N* = 12 statistical comparisons).

## Results

### 3.1 Behavioural data

Reaction times (RTs) were recorded during performance of a computerised Symbol Digit Modalities Test (SDMT). Across all subjects and trials, mean RT was 1.59 ± 0.51 s with an accuracy of 98.1 ± 1.7%. Figure 3 shows the evolution of RTs across SDMT trials at the group level, revealing a gradual decrease in RTs as subjects completed more trials. To quantify individual differences in task improvement, a separate linear regression model was fitted for each subject. For 28 out of 37 subjects (75.7%), the resulting slope was negative, indicating faster responses over time. At the group level, these slopes significantly differed from zero (Wilcoxon signed-rank test, *p* = 1 · 10^−7^). Based on the average fitted slope across subjects, RTs decreased by 0.248 s over the 128 trials.

**Figure 3.**
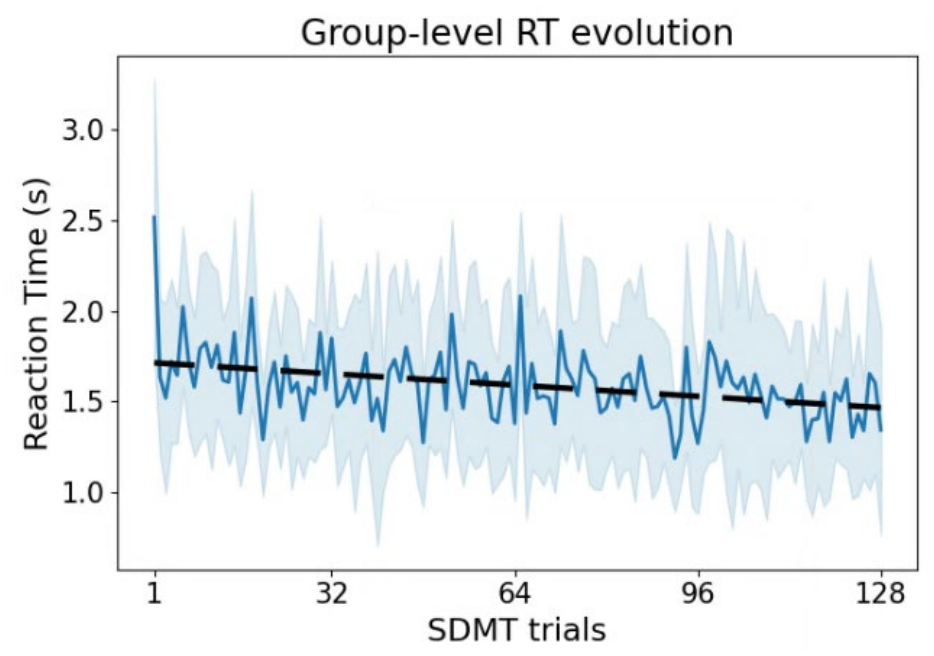
Group-level evolution of RTs across SDMT trials. All subjects were presented with the same stimulus sequence of 128 trials, such that RTs were averaged across subjects for each trial. The blue solid line represents the trial-wise group-average RT, with the shaded area indicating the standard deviation across subjects. The black dashed line shows a linear fit of the group-level RTs as a function of trial number.

To ensure that extreme RT values did not drive these effects, the analysis was repeated using robust regression with a Huber loss function. This approach yielded negative slopes in 31 subjects (83.8%), again showing a significant group-level effect (Wilcoxon signed-rank test, *p* = 3 · 10^−6^) and a comparable total RT decrease (0.235 s), confirming the improvement in task performance over the course of the paradigm.

### 3.2 Model inference and reproducibility

TDE-DyNeMo was run to extract six modes from the MEG data. Model hyperparameters are reported in the Supplementary Materials (Section 3, Table S1). After matching modes across the best four runs, spatial PSD maps exhibited highly consistent properties across runs (Supplementary Materials Section 2, Figure S1). The spatial PSD characteristics of the inferred modes were also qualitatively similar to those reported in previous DyNeMo studies.^13,19^ For subsequent analyses, we selected the DyNeMo run with the lowest free energy among the best four models.

### 3.3 General network description

Figure 4 presents the temporal, spatial, and spectral description of the inferred DyNeMo networks. The evoked network response captures task-related temporal dynamics averaged across trials, while spatio-spectral properties are represented by mode-specific spatial maps, coherence networks, and power spectral density (PSD) profiles.

**Figure 4.**
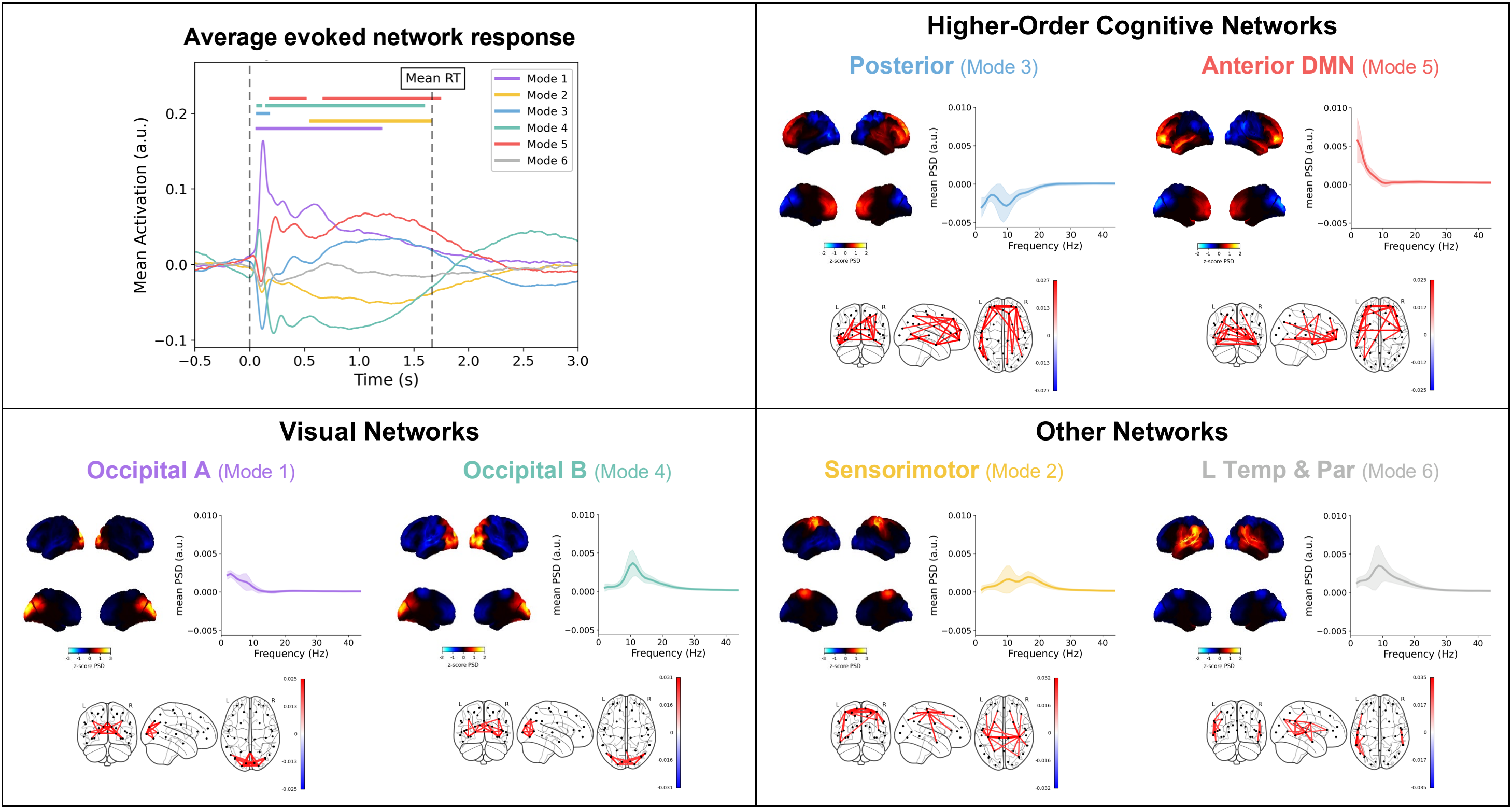
Description of the inferred TDE-DyNeMo networks. The top left box shows the group-level evoked network response averaged across trials following baseline correction. Dotted vertical lines indicate stimulus onset and mean reaction time, while the top horizontal lines indicate time points where the event-related activation is significantly different from zero (max t-stat permutation, *N* = 10 000, *p* < 0.05). The remaining boxes display the spatio-spectral properties of each mode: spatial power maps (left), coherence networks (bottom), and PSD profiles averaged across brain parcels (right). Spatial maps were computed over the broadband frequency range of (1−45) Hz, followed by mode-wise z-scoring (across parcels) for visualisation. Only the 3% strongest edges are displayed in the coherence plots. Shaded areas around the PSD curves show the standard deviation across subjects.

#### Mode 1 – low-frequency occipital network

The stimulus-locked activation of mode 1 is significant between 50 and 1250 ms after stimulus onset, due to an increase in activity relative to baseline. Regarding the spatio-spectral properties, the mean PSD is increased across the lower frequencies. Interestingly, the theta range (4−8 Hz) stands out as the frequency range with the highest standard deviation across subjects. The core activity emerges in the cuneus, occipital pole, and posterior cingulate cortex regions. The strongest network connections are contained exclusively in the occipital cortex.

#### Mode 2 – sensorimotor network

Despite not showing any significant increase in activation with the task, this mode’s proportional activity is significantly decreased compared to baseline between 500-1650 ms post-stimulus. The mean PSD is increased in the alpha and beta frequency ranges. Spatially, the z-scored power map highlights the supramarginal gyrus (SMG), and both the medial and lateral sensorimotor cortex. These areas are also functionally connected, with the strongest edges connecting both hemispheres.

#### Mode 3 – posterior broadband suppression network

The temporal activation profile of mode 3 first shows significant deactivation near 100 ms. Later in the epoch window, this mode’s activation recovers towards baseline, although it does not significantly exceed baseline levels. Activation of this network is characterised by a broadband reduction of oscillatory power across frequencies, as reflected in its PSD profile. The prefrontal cortex and SMG exhibit relatively weaker suppression of oscillatory power (red regions in the z-scored spatial map), whereas the strongest reductions occur in the posterior and occipital regions. The coherence profile indicates prominent functional coupling between frontal and parietal regions. Mode 3 shows similarities to the previously described posterior default mode network (DMN) states^28,42,43^, while also sharing features with parietal alpha networks identified in previous HMM and DyNeMo studies.^28,43^ We refer to this mode as the posterior network throughout the Results section.

#### Mode 4 – alpha occipital network

Mode 4 is characterised by a small, yet significant activation peak at 50 ms post-stimulus compared to baseline, followed by significant deactivation until 1650 ms post-stimulus. A prominent alpha peak in the mean PSD, together with a spatial focus on the occipital regions, points towards an occipital alpha network. On top of the regions displayed in mode 1’s spatial map, here, middle and superior occipital, alongside superior parietal regions are also highlighted.

#### Mode 5 – anterior default mode network

Mode 5 is significantly activated both early (250-500 ms) and later (600-1500 ms) during the epoch window. The spectral activity of this mode is only increased at lower frequencies, which contain the theta range. The spatial PSD map reveals a strong localisation in the prefrontal regions (ventrolateral, superior, orbitofrontal, inferior dorsal) and the anterior temporal regions, which can also be seen through mode 5’s coherence network. These spatio-spectral characteristics strongly correspond to the anterior default mode network (aDMN) described in both HMM and DyNeMo literature.^13,14,42^ This network has also been referred to as the prefrontal theta network in previous investigations of large-scale network activity during cognitive task performance.^18,44,29^

#### Mode 6 – non-stimulus-modulated lateralised temporoparietal network

The activation of mode 6 is not significantly modulated by the task relative to baseline activity. The spatial topography displays the superior and posterior temporal, SMG, and angular regions. Interestingly, this network is strongly lateralised and mainly captures areas in the left hemisphere. We can also observe this lateralisation in the coherence plot (axial slice).

### 3.4 Slow trends

Having provided a general description of the inferred DyNeMo networks, we next examined slow trends in network expression over the course of the task. Figure 5 presents the evolution of each network’s proportional activity as a function of task progression. Early into the paradigm, several networks exhibited rapid changes in activation. More specifically, the posterior network (mode 3) and aDMN (mode 5) showed a marked decrease, while the occipital B (mode 4) and non-stimulus-modulated temporoparietal (mode 6) networks increased in expression.

**Figure 5.**
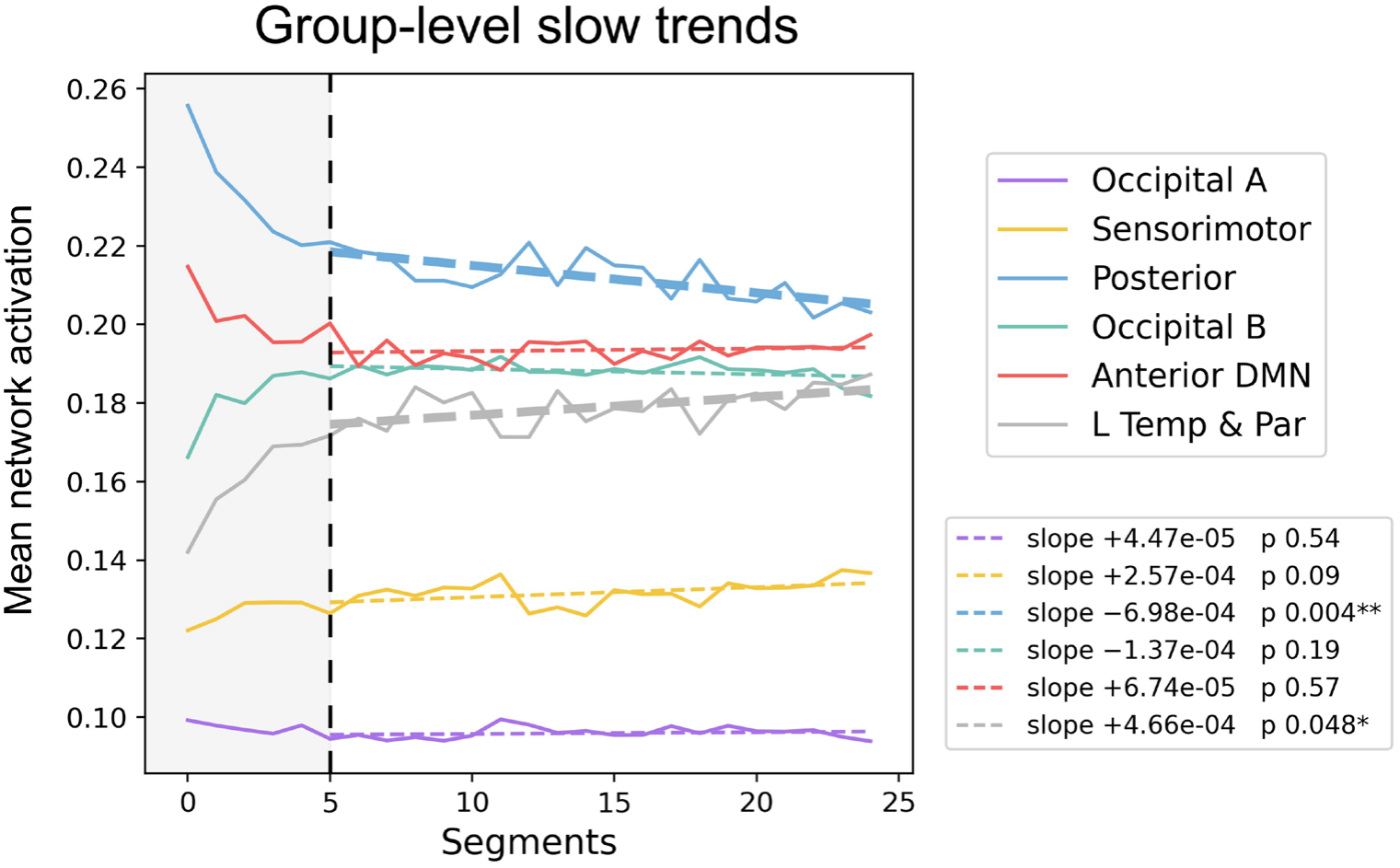
Slow evolution in DyNeMo network expression over the task. DyNeMo time courses for each subject were divided into non-overlapping segments, each containing a fixed number of consecutive trials (here, 25 segments of 5 trials each). For each segment, the mean activation across all time points was computed, with colored solid lines indicating the network-wise group average. Linear fits were applied to the segment-wise metrics to quantify slow trends, excluding the first 5 segments due to early-task transients (grey shaded area). Slopes and associated *p*-values were computed for each network, with *p*-values corrected for multiple comparisons across networks using FDR (*p* < 0.05*, *p* < 0.01**). Linear fits corresponding to networks with significant slopes are shown in bold.

To focus on trends beyond the initial transient phase, the first 25 trials were excluded to prevent these early changes from dominating the overall slope estimates. Across the remaining trials, several networks continued to exhibit gradual changes in expression. In particular, the posterior network showed a significant decrease over time (*p* = 0.004), whereas the non-stimulus-modulated mode 6 showed a significant increase (*p* = 0.048). The remaining networks did not show further significant changes beyond the early task period, indicating relatively stable network expression thereafter. When considering the full task period (1-128 trials), all 6 networks exhibited significant trends after correction for multiple comparisons. Lastly, the observed trends were robust to variation in the number of trials included per segment (Supplementary Materials, Section 4).

### 3.5 Relationship between trial-wise network occupancy and behaviour

We next examined trial-level coupling between DyNeMo network occupancy and RTs. Figure 6 shows, for each network, the relationship between network occupancy and RT across trials at the group level. Significant correlations were observed for several DyNeMo networks. Posterior (mode 3) occupancy showed a positive correlation with RT (*r* = 0.36, *p* = 1.58 · 10^−4^), indicating that more posterior network activation leads to slower responses. In contrast, the occipital A (low-frequency occipital; *r* = −0.25, *p* = 0.012) and the aDMN (*r* = −0.24, *p* = 0.012) showed significant negative correlations. Trial-level network occupancies in the sensorimotor (*r* = −0.07, *p* = 0.48), occipital B (alpha occipital; *r* = 0.13, *p* = 0.21), and non-stimulus-modulated lateralised temporoparietal (*r* = −0.05, *p* = 0.54) networks showed no correlation with RT. Supplementary Figure S4 (Supplementary Section 5) shows the equivalent of Figure 6, but including the outlier at the first trial. Interestingly, the color-coded trial progression from Figure 6 revealed a clear visual gradient across trials for several networks, suggesting systematic changes in network–behaviour relationships over the course of the task.

**Figure 6.**
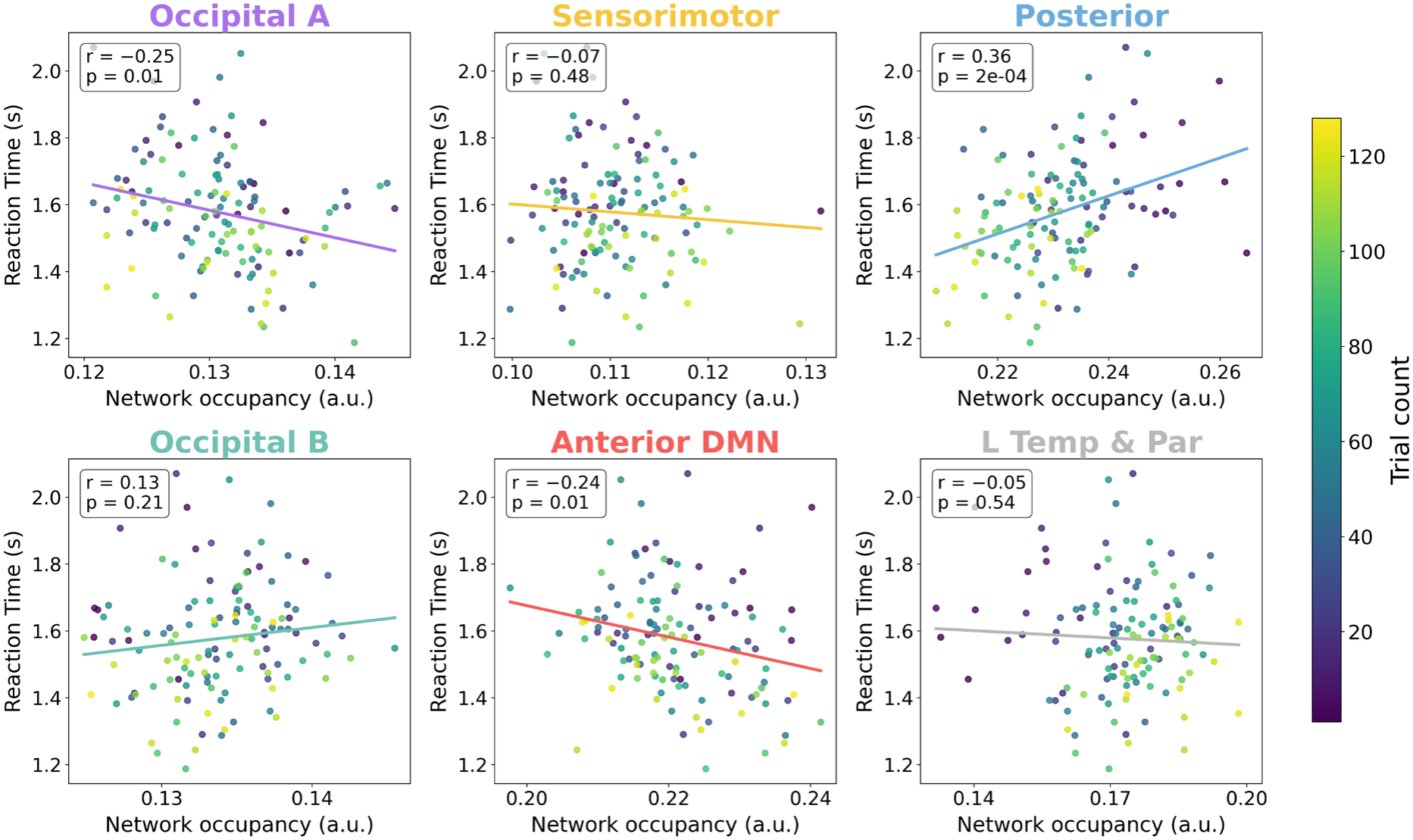
Correlations between trial-level network occupancy and reaction times (RTs). For each trial, network occupancy (i.e., mean DyNeMo activation over the stimulus-to-response interval) and RT were extracted. Each dot represents a single trial, with values averaged across subjects, and dots color-coded by trial count (2–128 SDMT trials). Group-level coupling between network occupancy and RT was quantified using Pearson’s correlation (r) for each network, with *p*-values (p) adjusted for multiple comparisons (*N* = 6 networks) using FDR.

Next, we ran the LME described in Section 2.6.3 to quantify how network occupancy and trial progression predict RTs. An overview of the fixed-effect estimates, trial-dependent network occupancy effects, and associations between subject-specific random effects and cognitive performance measures is provided in Figure 7. Model outputs are reported in Supplementary Materials (Section 6, Table S2). To minimise the influence of early-task transients, the main analysis was performed using trials 26–128, thereby focusing on the more stable phase of task performance. Within this trial range, we compared the main LME model specified in Equation (1) with a full interaction model containing stimulus- and trial-related interaction terms for all six DyNeMo networks. The additional interaction terms did not significantly improve model fit (*χ*^2^(8) = 9.54, *p* = 0.30), and therefore the main LME model was retained. Results of the full interaction LME model are provided in Supplementary Materials (Section 6, Table S3). As a sensitivity analysis, we fitted the main LME model using the full trial range (2–128; excluding the outlier at the first trial). Results are reported in Supplementary Materials (Section 8, Table S4).

**Figure 7.**
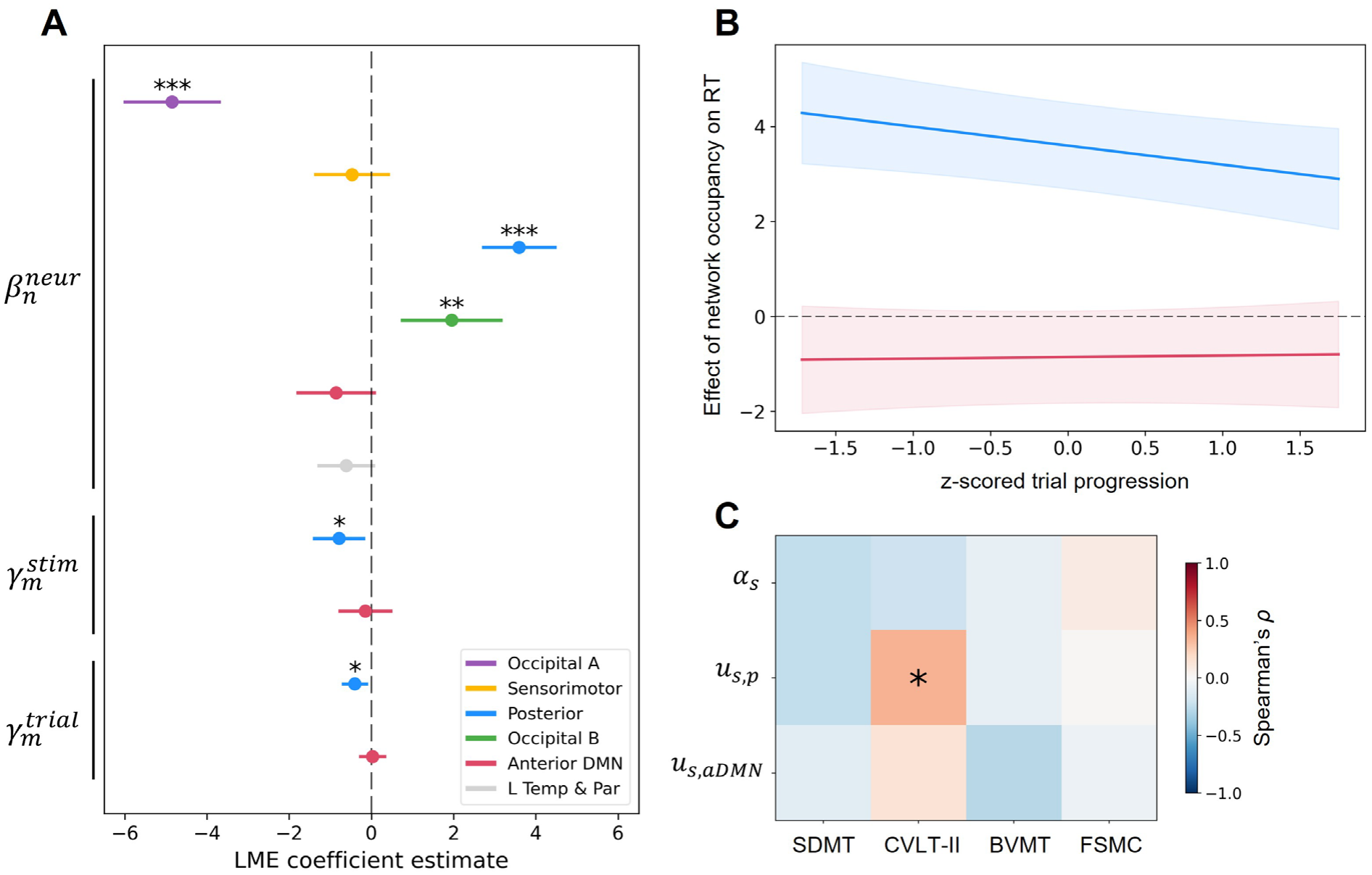
Overview of the linear mixed-effects (LME) results. **(A)** Fixed-effect estimates of the LME model predicting trial-level reaction times (RTs). Each estimate is color-coded by the corresponding network predictor and is shown as a dot with its 95% confidence interval (CI). (*p* < 0.05*, *p* < 0.01**, *p* < 0.001***). **(B)** Visualisation of the trial-dependent effects of network occupancy on RT. Solid lines represent the estimated conditional effects of posterior network (blue) and anterior DMN (red) occupancy across trial progression, derived from the occupancy x trial progression interaction terms in the LME model. Shaded regions indicate 95% CIs. **(C)** Correlations between subject-specific random effects and cognitive performance measures. Spearman’s *ρ* values are represented using a diverging colormap. The rows correspond to the random effects from the LME model and include the subject-specific intercept (*α_s_*) as well as random slopes for posterior network (*u_s_*_,*p*_), and anterior DMN (*u_s_*_,*aDMN*_) predictors. Each column specifies a cognitive measure (SDMT, CVLT-II, BVMT, FSMC). *p*-values were obtained using permutation testing (*N* = 10 000) and were not corrected for multiple comparisons (*p* < 0.05*).

Figure 7A shows the estimated fixed-effects. Trial-wise network occupancy showed significant associations with RT across several DyNeMo networks. Posterior (*β^neur^_n_* = 3.596, *p* < 0.001) and occipital B (*β^neur^_n_* = 1.958, *p* = 0.002) network occupancies were positively associated with RT, indicating that increased activation of these networks was linked to slower responses. In contrast, occipital A (*β^neur^_n_* = −4.844, *p* < 0.001) occupancy was negatively associated with RT, suggesting trials with greater activation were associated with faster responses. Associations for the sensorimotor, aDMN, and non-stimulus-modulated temporoparietal networks were not significant (*p* > 0.05).

Estimated effects for the interaction terms are also displayed in Figure 7A. First, we examined whether the relationship between network activation and RT differed between Match and Non-match trials. The posterior network showed a significant stimulus-dependent modulation of its association with RT (*γ^stim^_m_* = −0.782, *p* = 0.016), with a stronger positive association between posterior network activation and RT during Non-match compared with Match trials. Second, we assessed whether the relationship between network activation and RT changed over the course of the task. The negative interaction observed for the posterior network (*γ^trial^_m_* = −0.400, *p* = 0.015) indicates that its positive association with RT gradually weakened as subjects completed more trials. This effect is visualised in Figure 7B.

Figure 7C displays correlations between subject-specific random-effect estimates and cognitive test scores. We observe a positive association between posterior network random slopes (*u_s_*_,*p*_) and CVLT-II scores (*ρ* = 0.35, *p* = 0.030). A trend-level association was additionally observed between aDMN random slopes (*u_s_*_,*aDMN*_) and BVMT scores (*ρ* = −0.28, *p* = 0.100).

## Discussion

Large-scale brain network dynamics during cognitive tasks are commonly summarised using time- or trial-averaged measures, implicitly treating network activity as stable across the task. However, behavioural performance during a single task is known to fluctuate across multiple timescales, and recent time-resolved modelling approaches now allow these fluctuations to be studied at the level of fast, ongoing network dynamics. Here, using TDE-DyNeMo, we show that task-related network activity exhibits both slow temporal trends and behaviourally relevant trial-level fluctuations. These findings suggest that ongoing network dynamics are not merely neurophysiological background activity but reflect changes in cognitive performance. More broadly, our results highlight the importance of accounting for the temporal evolution of network activity within tasks to better understand how functional brain networks support cognition.

### 4.1 Multiscale dynamics of the posterior network

One of the modes emerging from our data-driven inference corresponds to a posterior network. Our time-evolution analysis indicated a gradual decrease in this network’s expression throughout the task. An fMRI study by Chein et al. reported a similar pattern, in which prolonged paired-associate learning led to reduced activation in frontal and parietal regions, interpreted as reflecting practice-related reductions in the need for task-related processing.^45^ Notably, whereas such changes were observed over a timescale of approximately 90 minutes, our results suggest that similar within-task adaptations may emerge over much shorter durations (approximately 8 minutes).

Behaviourally, trials with greater posterior network occupancy were associated with slower reaction times (RTs). This effect was stronger during non-match trials, in which the presented stimulus conflicts with the response key. An interaction term considering trial progression further revealed that the association between posterior network occupancy and RTs was stronger early in the task and diminished thereafter. Together, these findings suggest that the behavioural relevance of posterior network activity decreases as the task progresses.

Extending its temporal and behavioural characterisation, this posterior network exhibits broadband reductions in oscillatory power, most pronounced in the alpha and lower-frequency ranges, with the strongest oscillatory suppression localised to occipital regions. This is consistent with event-related desynchronisation (ERD) frameworks, where decreases in alpha-band power may reflect selective prioritisation of task-relevant processing.^46,47^ Although oscillatory suppression was strongest in posterior regions, the accompanying frontoparietal coherence pattern suggests that this network supports coordinated large-scale interactions extending beyond the posterior areas. Together, these findings identify a spectrally defined posterior network whose expression and behavioural relevance change across task performance.

### 4.2 Cycles and default mode network dynamics

Our findings can be interpreted via the sub-second functional network cycles described by van Es et al.^28^ Here, we interpret the posterior network as corresponding to a combination of the posterior DMN (pDMN) and parietal alpha network (PAN) described by Higgins et al.^43^ and van Es et al.^28^ The cycles framework then posits a rapid alternation between external and internal processing brain states, with pDMN/PAN engagement representing an important component of the internal processing phase. Within this framework, RTs are fastest during the external processing phase and slowest during pDMN/PAN activation, due to the requirement for a time-consuming shift back to the external processing phase of the cycle.

At the session level, the cycles framework offers an explanation for the gradual decrease we see in posterior network occupancy. Notably, Higgins et al.^43^ and van Es et al.^28^ have shown that pDMN/PAN activation coincides with offline memory replay. As such, early in our sessions, increased pDMN/PAN activation may support the formation of task-related associations with the SDMT key, possibly through offline memory replay. As the session progresses, these task-related associations may become more established, reducing the need for repeated pDMN/PAN engagement and therefore allowing more efficient transitions towards externally oriented processing, consistent with the observed gradual improvement in RTs.

Our DyNeMo inference also identified a second higher-order cognitive mode corresponding to the anterior DMN (aDMN). In contrast to the posterior network, aDMN activity and its trial-level association with RT remained stable throughout the analysed task period (trials 26–128). Together, these findings suggest that anterior and posterior DMN components, despite both contributing to internally oriented processing, exhibit distinct temporal trajectories during cognitive task performance, with posterior network expression gradually decreasing over time while aDMN expression remains comparatively stable.

### 4.3 Role of paradigm design

When investigating the time evolution of neural activity throughout a cognitive task, the paradigm design itself may influence the observed dynamics. In the present study, the computerised SDMT was implemented as a response-paced task, such that task progression depended on the participants’ response speed at each trial. In this context, Teng et al. used fMRI during a symbol decoding paradigm adapted from the SDMT to reveal short-term (∼2 min) increases in dorsal attention network (DAN) engagement during a self-paced, but not externally paced, version of the same paradigm.^48^ On longer timescales (∼10 min), however, DAN activation decreased regardless of pacing condition or cognitive load, suggesting that pacing-related effects may primarily be expressed at shorter timescales. More broadly, these considerations suggest that in self-paced paradigms, slow neural trends are better characterised relative to task progression rather than absolute time, since elapsed time does not necessarily reflect equivalent task stages across different participants. Another important feature of our paradigm was that the key (i.e., correct symbol-digit mapping) remained constant throughout the task, likely facilitating within-session learning. Together, these design features remind us that observed time-evolution effects may reflect both intrinsic cognitive processes and the temporal structure imposed by the task.

### 4.4 Individual variability and future directions

In exploratory analyses, inter-individual variability in trial-level network–behaviour coupling was associated with neuropsychological performance measures. Specifically, individuals with higher verbal learning and memory performance (CVLT-II) showed a stronger positive association between posterior network occupancy and RT. This exploratory finding highlights the potential of our analysis approach for investigating altered network–behaviour coupling in neurological conditions affecting cognition and fatigue, such as multiple sclerosis.

A limitation of our study relates to the trial-specific contextual information incorporated into the LME model. Although we modelled differences in stimulus type (Match/Non-match), response accuracy could not be included as a predictor due to the participants’ high accuracy on the computerised SDMT. In addition, we did not investigate pre-stimulus network occupancy, despite evidence that this context can influence HMM network activity post-event onset.^49^ Incorporating these features may help further disentangle the sources of within-task behavioural variability.

## Conclusion

This work demonstrates that ongoing large-scale brain network activity evolves over the course of a cognitive task. Using TDE-DyNeMo applied to task-MEG data, we show that network expression changes both gradually over time and in relation to trial-level behavioural variability. A posterior network resembling the posterior DMN exhibited a progressive reduction in expression across the task, while its association with reaction times became weaker as the task progressed. In contrast, the anterior DMN showed more stable involvement throughout the task. Together, these findings demonstrate that large-scale functional networks do not maintain fixed levels of expression throughout cognitive performance, but continuously and meaningfully evolve as task performance unfolds.

## Data Availability

The data used for this study are not publicly available. Researchers interested in a collaboration are welcome to contact the senior authors (Jeroen Van Schependom and Guy Nagels).

## Code Availability

The analyses were performed exclusively in Python using osl-ephys (version 1.0.0) and osl-dynamics (version 2.1.1) packages. Both Python packages are publicly accessible on the OHBA Analysis Group GitHub: https://github.com/ohba-analysis. Analysis scripts written in Python are available upon request from the corresponding author.

## Acknowledgments

The authors would like to thank all participants for their precious time and dedication for contributing to this research. The MEG data collection was enabled by a grant from the Belgian Charcot Foundation and an unrestricted research grant by Genzyme-Sanofi awarded to G.N., who is a senior clinical research fellow of the Fonds Wetenschappelijk Onderzoek (FWO) Flanders (1805620N). O.B. is funded by FWO, under grant number 1109225N.

## Contributions

O.B. conducted the analysis and wrote the manuscript. J.V.S. was the main supervisor of the work and helped write and review the manuscript. D.V., C.G., M.W., and G.N. provided support regarding the analysis methods and provided comments during the manuscript writing.

## References

1. Breit, M., Scherrer, V., Tucker-Drob, E. M. & Preckel, F. The stability of cognitive abilities: A meta-analytic review of longitudinal studies. Psychological Bulletin 150, 399–439 (2024).

2. Gustavson, D. E. et al. Stability of general cognitive ability from infancy to adulthood: A combined twin and genomic investigation. Proceedings of the National Academy of Sciences 122, e2426531122 (2025).

3. Lyons, M. J. et al. A longitudinal twin study of general cognitive ability over four decades. Developmental Psychology 53, 1170–1177 (2017).

4. Jensen, A. R. Reaction Time and Psychometric g. in *A Model for Intelligence* (ed. Eysenck, H. J.) 93–132 (Springer, Berlin, Heidelberg, 1982). doi:10.1007/978-3-642-68664-1_4.

5. Hultsch, D. F., MacDonald, S. W. S. & Dixon, R. A. Variability in reaction time performance of younger and older adults. J Gerontol B Psychol Sci Soc Sci 57, P101-115 (2002).

6. Fougnie, D., Suchow, J. W. & Alvarez, G. A. Variability in the quality of visual working memory. Nat Commun 3, 1229 (2012).

7. Salthouse, T. A. The processing-speed theory of adult age differences in cognition. Psychol Rev 103, 403–428 (1996).

8. Kiesel, A. et al. Control and interference in task switching--a review. Psychol Bull 136, 849– 874 (2010).

9. Warm, J. S., Parasuraman, R. & Matthews, G. Vigilance requires hard mental work and is stressful. Hum Factors 50, 433–441 (2008).

10. Bressler, S. L. & Menon, V. Large-scale brain networks in cognition: emerging methods and principles. Trends Cogn Sci 14, 277–290 (2010).

11. Liu, M., Amey, R. C., Backer, R. A., Simon, J. P. & Forbes, C. E. Behavioral Studies Using Large-Scale Brain Networks – Methods and Validations. Front. Hum. Neurosci. 16, (2022).

12. Baker, A. P. et al. Fast transient networks in spontaneous human brain activity. eLife 3, e01867 (2014).

13. Gohil, C. et al. Mixtures of large-scale dynamic functional brain network modes. NeuroImage 263, 119595 (2022).

14. Vidaurre, D. et al. Spontaneous cortical activity transiently organises into frequency specific phase-coupling networks. Nat Commun 9, 2987 (2018).

15. Van Schependom, J. et al. Altered transient brain dynamics in multiple sclerosis: Treatment or pathology? Hum Brain Mapp 40, 4789–4800 (2019).

16. Ǫuinn, A. J., et al. Task-Evoked Dynamic Network Analysis Through Hidden Markov Modeling. Frontiers in Neuroscience 12, (2018).

17. Vidaurre, D. et al. Discovering dynamic brain networks from big data in rest and task. NeuroImage 180, 646–656 (2018).

18. Rossi, C. et al. A data-driven network decomposition of the temporal, spatial, and spectral dynamics underpinning visual-verbal working memory processes. Commun Biol 6, 1–12 (2023).

19. Gohil, C. et al. Dynamic network analysis of electrophysiological task data. Imaging Neuroscience 2, 1–19 (2024).

20. Coleman, S. C., et al. The development of dynamic networks supporting attentional flexibility. SSRN Scholarly Paper at 10.2139/ssrn.5552838 (2025).

21. Parasuraman, R. Memory Load and Event Rate Control Sensitivity Decrements in Sustained Attention. Science 205, 924–927 (1979).

22. Grier, R. A. et al. The vigilance decrement reflects limitations in effortful attention, not mindlessness. Hum Factors 45, 349–359 (2003).

23. Reteig, L. C., van den Brink, R. L., Prinssen, S., Cohen, M. X. & Slagter, H. A. Sustaining attention for a prolonged period of time increases temporal variability in cortical responses. Cortex 117, 16–32 (2019).

24. MacDonald, S. W. S., Nyberg, L. & Bäckman, L. Intra-individual variability in behavior: links to brain structure, neurotransmission and neuronal activity. Trends in Neurosciences 29, 474– 480 (2006).

25. Ratcliff, R. & McKoon, G. The diffusion decision model: theory and data for two-choice decision tasks. Neural Comput 20, 873–922 (2008).

26. Bellgrove, M. A., Hester, R. & Garavan, H. The functional neuroanatomical correlates of response variability: evidence from a response inhibition task. Neuropsychologia 42, 1910– 1916 (2004).

27. Yarkoni, T., Barch, D. M., Gray, J. R., Conturo, T. E. & Braver, T. S. BOLD Correlates of Trial-by-Trial Reaction Time Variability in Gray and White Matter: A Multi-Study fMRI Analysis. PLOS ONE 4, e4257 (2009).

28. van Es, M. W. J. et al. Large-scale cortical functional networks are organized in structured cycles. Nat Neurosci 1–11 (2025) doi:10.1038/s41593-025-02052-8.

29. Burta, O. et al. Temporally Defined Brain Network Activation Associated With Slowed Information Processing Speed in Multiple Sclerosis. Human Brain Mapping 47, e70478 (2026).

30. Benedict, R. H. et al. Brief International Cognitive Assessment for MS (BICAMS): international standards for validation. BMC Neurology 12, 55 (2012).

31. Smith, A. The Symbol-Digit Modalities Test: A Neuropsychologic Test of Learning and Other Cerebral Disorders. Special Child Publications 83–91 (1968).

32. Strober, L. et al. Sensitivity of conventional memory tests in multiple sclerosis: comparing the Rao Brief Repeatable Neuropsychological Battery and the Minimal Assessment of Cognitive Function in MS. Mult Scler 15, 1077–1084 (2009).

33. Benedict, R. H. B., Schretlen, D., Groninger, L., Dobraski, M. & Shpritz, B. Revision of the Brief Visuospatial Memory Test: Studies of normal performance, reliability, and validity. Psychological Assessment 8, 145–153 (1996).

34. Penner, I. K. et al. The Fatigue Scale for Motor and Cognitive Functions (FSMC): validation of a new instrument to assess multiple sclerosis-related fatigue. Mult Scler 15, 1509–1517 (2009).

35. van Es, M. W. J., Gohil, C., Quinn, A. J. & Woolrich, M. W. osl-ephys: a Python toolbox for the analysis of electrophysiology data. Front. Neurosci. 19, 1522675 (2025).

36. Gohil, C. et al. osl-dynamics, a toolbox for modeling fast dynamic brain activity. Elife 12, RP91949 (2024).

37. Kuhn, H. W. The Hungarian method for the assignment problem. Naval Research Logistics Quarterly 2, 83–97 (1955).

38. Alonso, S. & Vidaurre, D. Toward stability of dynamic FC estimates in neuroimaging and electrophysiology: Solutions and limits. Network Neuroscience 7, 1389–1403 (2023).

39. Quinn, A. J., et al. The GLM-spectrum: A multilevel framework for spectrum analysis with covariate and confound modelling. Imaging Neuroscience 2, 1–26 (2024).

40. Huber, P. J. Robust Regression: Asymptotics, Conjectures and Monte Carlo. The Annals of Statistics 1, 799–821 (1973).

41. Seabold, S. & Perktold, J. Statsmodels: Econometric and Statistical Modeling with Python. SciPy 2010 (2010) doi:10.25080/Majora-92bf1922-011.

42. Gohil, C. et al. Canonical Hidden Markov Model Networks for studying M/EEG. Imaging Neuroscience 4, IMAG.a.1190 (2026).

43. Higgins, C. et al. Replay bursts in humans coincide with activation of the default mode and parietal alpha networks. Neuron 109, 882–893.e7 (2021).

44. Rossi, C. et al. Disrupted working memory event-related network dynamics in multiple sclerosis. Commun Biol 7, 1–16 (2024).

45. Chein, J. M. & Schneider, W. Neuroimaging studies of practice-related change: fMRI and meta-analytic evidence of a domain-general control network for learning. Cognitive Brain Research 25, 607–623 (2005).

46. Klimesch, W. Alpha-band oscillations, attention, and controlled access to stored information. Trends in Cognitive Sciences 16, 606–617 (2012).

47. Foxe, J. J. & Snyder, A. C. The Role of Alpha-Band Brain Oscillations as a Sensory Suppression Mechanism during Selective Attention. Front. Psychol. 2, (2011).

48. Teng, J., Massar, S. A. A., Tandi, J. & Lim, J. Pace yourself: Neural activation and connectivity changes over time vary by task type and pacing. Brain and Cognition 137, 103629 (2019).

49. Makkinayeri, S. et al. Investigating brain network dynamics in state-dependent stimulation: A concurrent electroencephalography and transcranial magnetic stimulation study using hidden Markov models. *Brain Stimulation: Basic*, Translational, and Clinical Research in Neuromodulation 18, 800–809 (2025).

