## Supplementary Materials for "Distinct temporal trajectories of default mode network dynamics over the course of cognitive task performance"

#### 1. Technical details of MEG data processing

Before storing the recorded continuous MEG data, the MaxFilter software (Elekta, MaxFilter, version 2.2) transformed the data by compensating for close-by-artefacts and head movement using a temporal extension of the Signal Space Separation method (tSSS).[1]

##### Data preprocessing

All data processing steps were performed using the Oxford Centre for Human Brain Activity (OHBA) Software Library (OSL) package written in Python by the OHBA Analysis Group, University of Oxford, UK.[2] The pipeline was applied to each subject separately. First, the data was downsampled to 250 Hz and filtered using a 5th-order Butterworth IIR bandpass filter from 0.01–70 Hz. This filtering operation removes non-neurophysiological signals, but we also applied an additional notch filter centred at 50 Hz (width of 2 Hz) to suppress artefactual power line interference. Next, we identified both data segments and recording channels of bad signal quality through a generalised extreme Studentised deviate (ESD) test at a significance level of 0.1. Each retrieved segment of bad quality (forming a window of 500 samples) was annotated in the data. To remove remaining artefactual components, an automated independent component analysis (ICA) with dimension 64 was run. The independent components with the highest correlation to EOG/ECG channels were removed. Afterwards, the channels previously labelled as bad were reconstructed through spherical spline interpolation.[3]

##### Source reconstruction, parcellation, and sign-flipping

Before source reconstruction, each subject’s Polhemus headshape coordinates (acquired during MEG) were co-registered to their T1 MR scan using RHINO. An iterative process computes the optimal affine transformation between two spaces. Next, we used the Linearly Constrained Minimum Variance (LCMV) Beamformer to transform the preprocessed MEG data from sensor to source space.[4] The source reconstruction was carried out using a single-layer forward model on an 8 mm uniform dipole grid.

To reduce dimensionality in source space, the source-reconstructed data is parcellated into 38 cortical brain regions using an atlas derived from an ICA of fMRI data from the Human Connectome Project, previously used in ref[5]. Parcel-level time series were obtained as the first principal component of all voxel time series within each parcel, weighted by the spatial map’s coefficients. This approach, referred to as the spatial basis method in the OSL toolbox[2], has previously been applied in MEG source-level analyses.[5] To reduce the effect of magnetic field spread, we applied a symmetric multivariate leakage correction algorithm to the parcelled data.[5] This orthogonalisation procedure removes correlations at zero phase lag, while preserving non zero lag interactions for functional connectivity analyses.

So far, all processing steps were applied to single-subject data. MEG source reconstruction is characterised by inherent dipole ambiguity, posing a problem for analyses where all subjects’ data is concatenated. To counter this, we applied the sign-flipping algorithm proposed by Vidaurre et al. (parameters: parcels to flip = 20, number of iterations = 500).[6]

### 2. Consistency of DyNeMo spatial properties across runs

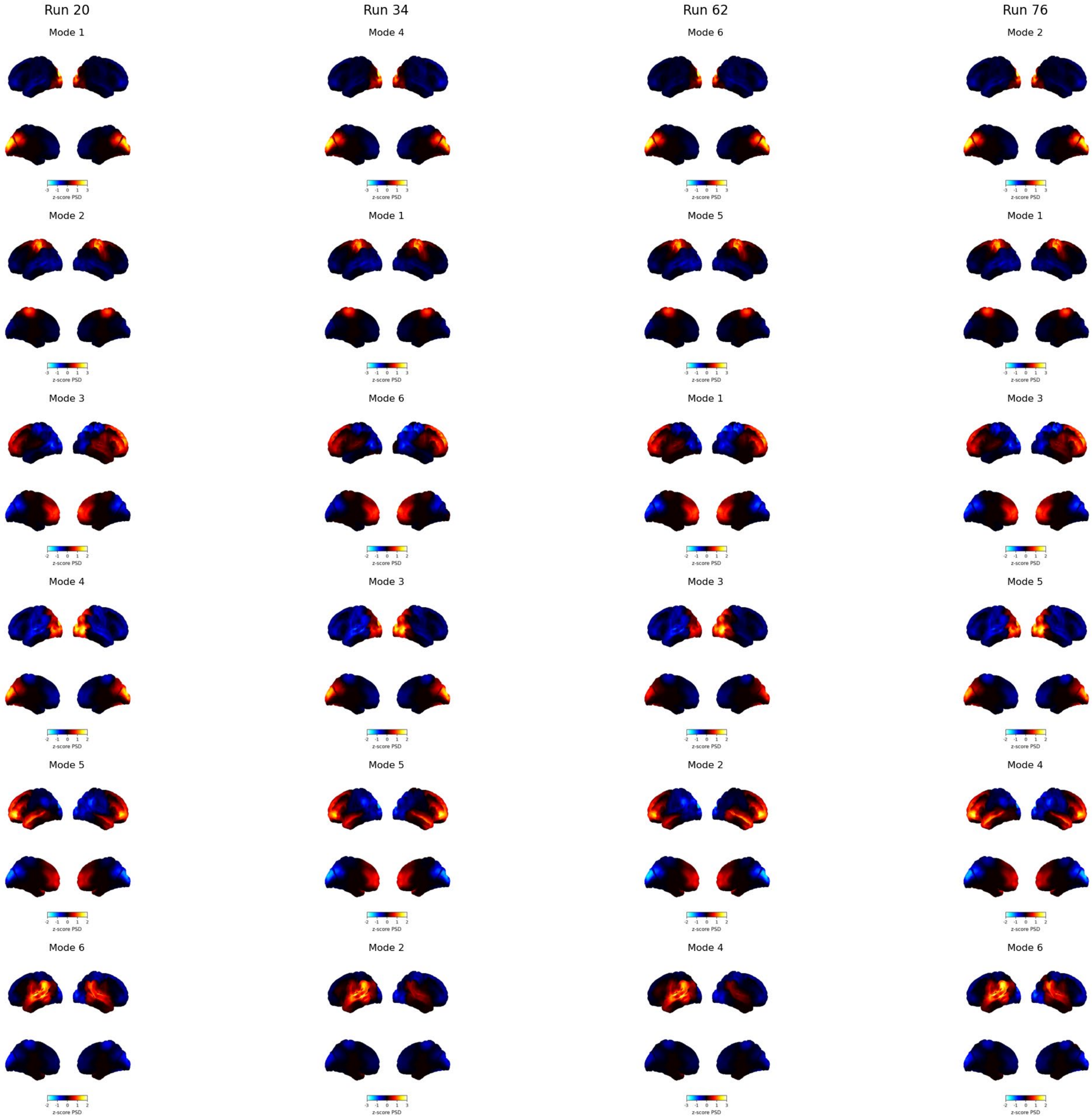


**Figure S1 Comparison of spatial profiles across DyNeMo runs.** Matching DyNeMo networks across the best four runs (see Section 2.4), we computed group-level spatial power spectral density maps (z-scored across parcels) for each mode. The resulting spatial maps are shown for each matched DyNeMo network (rows) across runs (columns).

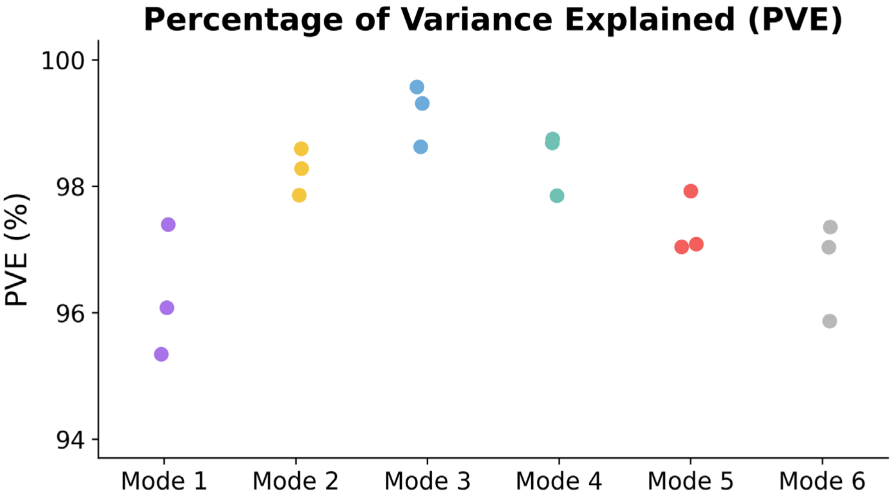


**Figure S2 Similarity in the inferred DyNeMo time courses across runs.** We report the percentage of variance explained (PVE) between the reference DyNeMo run (lowest free energy) and each of the remaining best runs after mode matching. For each mode, PVE was computed at the single-subject level using the matched DyNeMo time courses. Each dot represents the group-averaged PVE value for one pairwise comparison between the reference run and a non-reference run. All PVE values exceed 95%.

### 3. Hyperparameters

| DyNeMo process | Hyperparameter | Value |
| --- | --- | --- |
| TDE data preparation | embeddings | 15 |
| | PCs for PCA | 114 |
| | epochs | 5 |
| Random subset initialisation | number of initialisations | 20 |
| | take | 0.75 |
| | modes | 6 |
| | sequence length | 100 |
| | learning rate | 0.0005 |
| Model inference | batch size | 128 |
| | training epochs | 20 |
| | KL annealing sharpness | 20 |
| | KL annealing epochs | 10 |

**Table S1 Hyperparameters used for the data preparation and TDE-DyNeMo inference process.** Abbreviations: principal components (PCs), principal component analysis (PCA), Kullback-Leibler (KL). Further details can be found in[7].

### 4. Sensitivity analysis for Slow trends

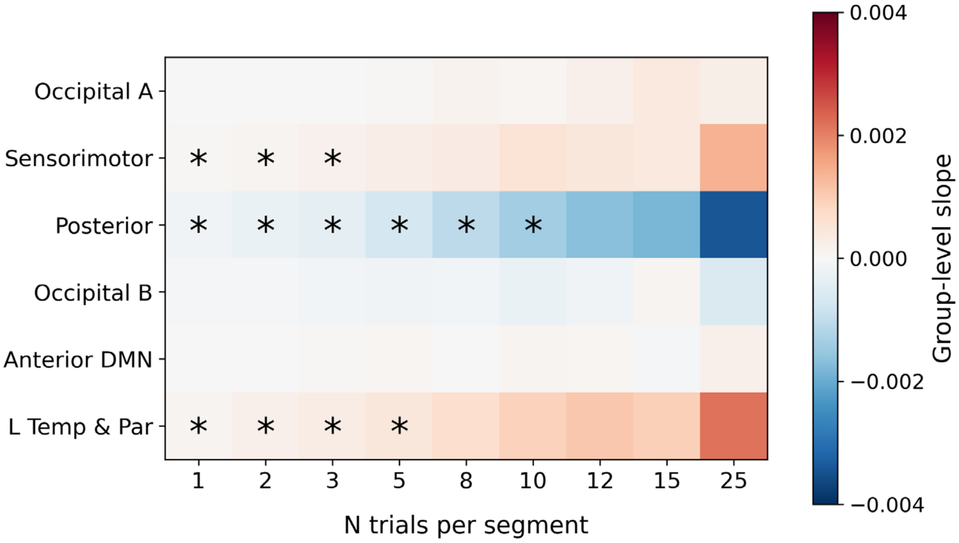



**Figure S3 Sensitivity analysis of group-level slow trends in DyNeMo network expression across different segment sizes.** Each column corresponds to a different choice of $N$, the number of consecutive SDMT trials included in each time segment. Colors on a diverging blue-red scale indicate the estimated group-level linear slope of network across task progression. The associated *p*-values were corrected for multiple comparisons (FDR, Benjamini-Hochberg) across networks, separately for each value of $N$ ($p < 0.05$*). The direction of the estimated slopes remained highly consistent across the different segment sizes, while their absolute magnitude generally increased with increasing N. As N increased, fewer networks showed trends reaching statistical significance because larger segments yielded fewer observations for estimating the linear trend.

### 5. Trial-level coupling including all trials

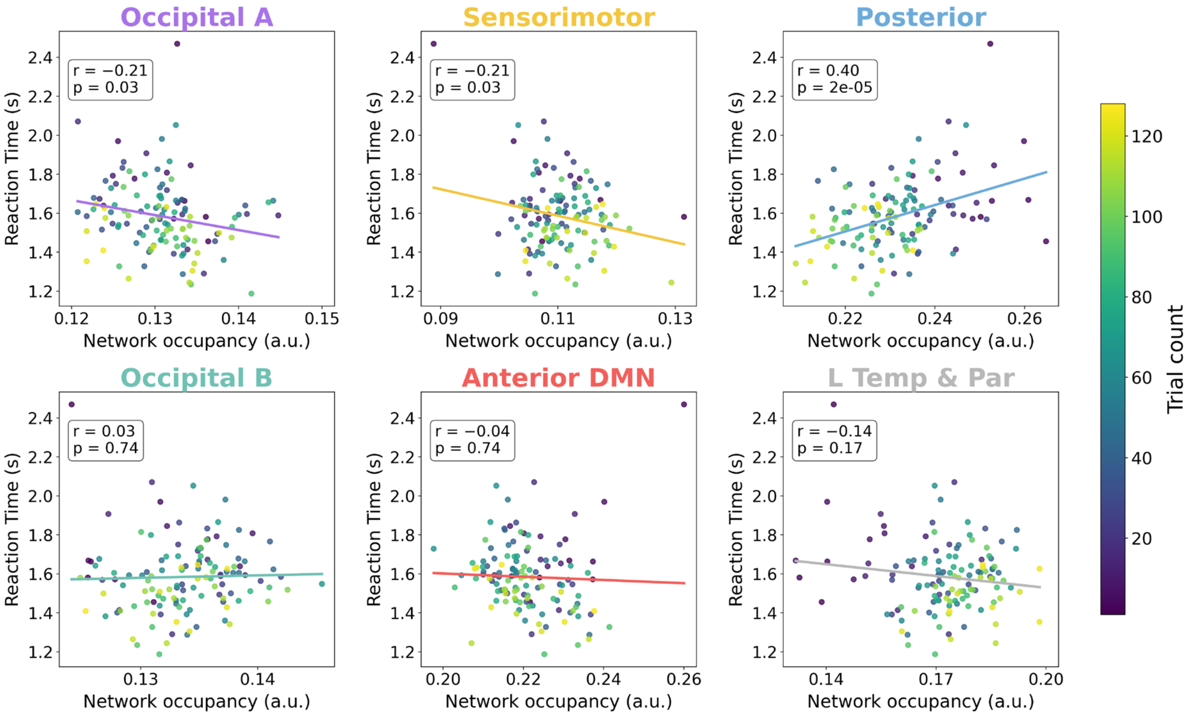


**Figure S4 Correlations between trial-level network occupancy and reaction times (RTs).** For each trial, network occupancy (i.e., mean DyNeMo activation over the stimulus-to-response interval) and RT were extracted. Each dot represents a single trial, with values averaged across subjects, and dots color-coded by trial count (1–128 SDMT trials). Group-level coupling between network occupancy and RT was quantified using Pearson’s correlation (r) for each network, with *p*-values (p) adjusted for multiple comparisons ($N = 6$ networks) using FDR.

### 6. Complete linear mixed-effects (LME) tables

$$RT_{s,t} = \alpha_s + \sum_{n=1}^{6} \beta_n^{neur} \, x_{s,t,n}^{neur} + \sum_{m \in C} (u_{s,m} + \gamma_m^{stim} x_t^{stim} + \gamma_m^{trial} x_t^{trial}) x_{s,t,m}^{neur} + \epsilon_{s,t}$$

| **Fixed Effect** | | coef. | S.E. | *p*-value | 95% CI |
|---|---|---|---|---|---|
| **Network occupancy** | $\beta_n^{neur}$ | | | | |
| **Occipital A** | | **−4.844** | **0.604** | **< 0.001** | **[−6.029, −3.660]** |
| Sensorimotor | | −0.466 | 0.470 | 0.321 | [−1.388, 0.455] |
| **Posterior** | | **3.596** | **0.463** | **< 0.001** | **[2.689, 4.503]** |
| **Occipital B** | | **1.958** | **0.632** | **0.002** | **[0.718, 3.197]** |
| Anterior DMN | | −0.854 | 0.494 | 0.084 | [−1.822, 0.114] |
| L Temp & Par | | −0.607 | 0.359 | 0.090 | [−1.310, 0.095] |
| **Interaction** | $\gamma_m^{stim}$ | | | | |
| **Posterior** | | **−0.782** | **0.324** | **0.016** | **[−1.416, −0.147]** |
| Anterior DMN | | −0.145 | 0.335 | 0.667 | [−0.802, 0.513] |
| **Interaction** | $\gamma_m^{trial}$ | | | | |
| **Posterior** | | **−0.400** | **0.164** | **0.015** | **[−0.722, −0.078]** |
| Anterior DMN | | 0.032 | 0.169 | 0.850 | [−0.300, 0.364] |
| **Random Effect** | | Var | S.E. | | |
| Intercept | $\alpha_s$ | 1.184 | 0.627 | | |
| Posterior slope | $u_{s,p}$ | 4.761 | 3.264 | | |
| Anterior DMN slope | $u_{s,aDMN}$ | 6.825 | 4.451 | | |
| N (observations) | | 3496 | | | |

**Table S2 Fixed and random effects from the main linear mixed-effects (LME) model predicting trial-level reaction times.** This analysis included reaction times and DyNeMo network occupancies from trials 26-128. Fixed effects are reported as regression coefficients (coef.) with corresponding standard errors (S.E.), *p*-values, and 95% confidence intervals. Random effects are reported as variance components (Var) for the subject-specific intercepts and slopes.

$$RT_{s,t} = \alpha_s + \sum_{n=1}^{6} (\beta_n^{neur} + \gamma_n^{stim} x_t^{stim} + \gamma_n^{trial} x_t^{trial})\, x_{s,t,n}^{neur} + \sum_{m \in C} (u_{s,m}) x_{s,t,m}^{neur} + \epsilon_{s,t}$$

| **Fixed Effect** | | coef. | S.E. | *p*-value | 95% CI |
|---|---|---|---|---|---|
| **Network occupancy** | $\beta_n^{neur}$ | | | | |
| **Occipital A** | | **−5.373** | **0.741** | **< 0.001** | **[−6.826, −3.920]** |
| Sensorimotor | | 0.119 | 0.613 | 0.846 | [−1.083, 1.321] |
| **Posterior** | | **3.568** | **0.484** | **< 0.001** | **[2.619, 4.516]** |
| **Occipital B** | | **2.176** | **0.801** | **0.007** | **[0.606, 3.746]** |
| Anterior DMN | | −0.755 | 0.522 | 0.148 | [−1.778, 0.268] |
| L Temp & Par | | −0.844 | 0.431 | 0.050 | [−1.688, 0.000] |
| **Interaction** | $\gamma_m^{stim}$ | | | | |
| Occipital A | | 1.137 | 0.837 | 0.175 | [−0.505, 2.778] |
| Sensorimotor | | −1.181 | 0.758 | 0.119 | [−2.667, 0.304] |
| Posterior | | −0.707 | 0.408 | 0.083 | [−1.506, 0.092] |
| Occipital B | | −0.578 | 1.021 | 0.572 | [−2.579, 1.423] |
| Anterior DMN | | −0.418 | 0.451 | 0.355 | [−1.302, 0.467] |
| L Temp & Par | | 0.591 | 0.474 | 0.212 | [−0.338, 1.521] |
| **Interaction** | $\gamma_m^{trial}$ | | | | |
| Occipital A | | −0.652 | 0.423 | 0.123 | [−1.481, 0.177] |
| Sensorimotor | | 0.116 | 0.379 | 0.760 | [−0.627, 0.858] |
| Posterior | | −0.289 | 0.206 | 0.160 | [−0.692, 0.114] |
| Occipital B | | 0.074 | 0.511 | 0.885 | [−0.928, 1.076] |
| Anterior DMN | | 0.300 | 0.229 | 0.190 | [−0.149, 0.749] |
| L Temp & Par | | −0.140 | 0.235 | 0.552 | [−0.599, 0.320] |
| **Random Effect** | | Var | S.E. | | |
| Intercept | $\alpha_s$ | 1.208 | 0.637 | | |
| Posterior slope | $u_{s,p}$ | 5.190 | 3.408 | | |
| Anterior DMN slope | $u_{s,aDMN}$ | 6.900 | 4.466 | | |
| N (observations) | | 3496 | | | |

**Table S3 Fixed and random effects from the full interaction linear mixed-effects (LME) model predicting trial-level reaction times.** Compared to the main LME model from Section 2.6.3, Equation (1), here, the interaction terms were specified for all DyNeMo networks (rather than only the cognitive networks). This analysis included reaction times and DyNeMo network occupancies from trials 26-128. Fixed effects are reported as regression coefficients (coef.) with corresponding standard errors (S.E.), *p*-values, and 95% confidence intervals. Random effects are reported as variance components (Var) for the subject-specific intercepts and slopes.

### 7. Consistency of LME results across DyNeMo runs

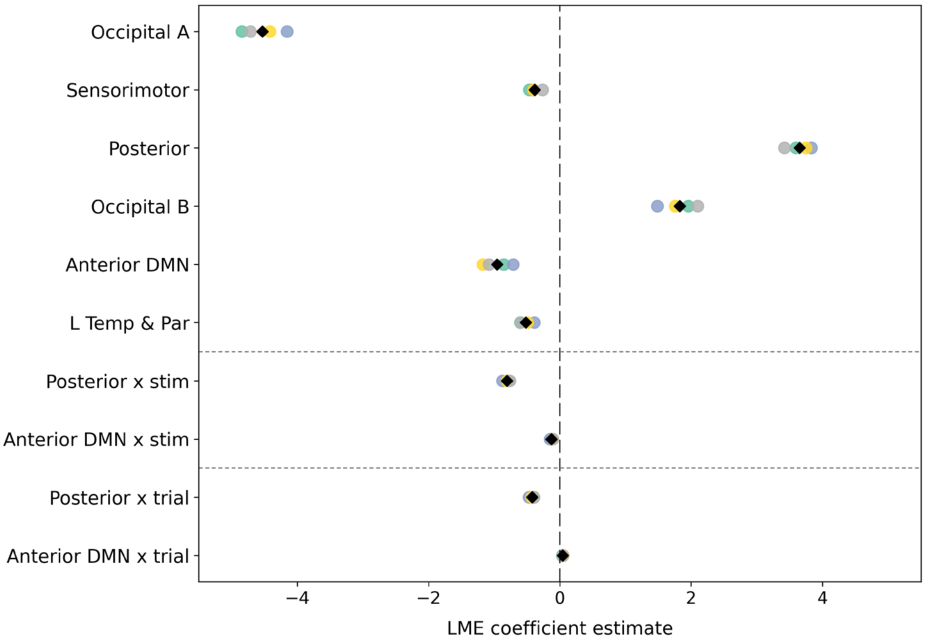


**Figure S5 Consistency of fixed-effect estimates from the main linear mixed-effects (LME) model across the four retained DyNeMo runs.** The results were obtained by fitting the LME model specified in Section 2.6.3 (Equation (1)) to each DyNeMo run independently. The x-axis shows the estimated LME coefficient, while the y-axis lists the different model terms, including six main effects of network occupancy on reaction time, two interactions between network occupancy and stimulus type, and two interactions between network occupancy and trial progression. Colored circles represent the coefficient estimates obtained from each DyNeMo run, and the black diamond denotes the mean estimate value across runs.

### 8. LME model for trial range 2–128

| **Fixed Effect** | | coef. | S.E. | *p*-value | 95% CI |
|---|---|---|---|---|---|
| **Network occupancy** | $\beta_n^{neur}$ | | | | |
| **Occipital A** | | **−5.343** | **0.563** | **< 0.001** | **[−6.446, −4.239]** |
| Sensorimotor | | −0.065 | 0.440 | 0.883 | [−0.928, 0.798] |
| **Posterior** | | **3.403** | **0.453** | **< 0.001** | **[1.418, 3.700]** |
| **Occipital B** | | **2.559** | **0.582** | **< 0.001** | **[0.718, 3.197]** |
| Anterior DMN | | −0.735 | 0.436 | 0.092 | [−1.590, 0.119] |
| **L Temp & Par** | | **−0.956** | **0.339** | **0.005** | **[−1.621, −0.292]** |
| **Interaction** | $\gamma_m^{stim}$ | | | | |
| **Posterior** | | **−0.648** | **0.295** | **0.028** | **[−1.226, −0.070]** |
| Anterior DMN | | −0.207 | 0.308 | 0.503 | [−0.811, 0.397] |
| **Interaction** | $\gamma_m^{trial}$ | | | | |
| Posterior | | −0.076 | 0.150 | 0.612 | [−0.369, 0.217] |
| **Anterior DMN** | | **−0.385** | **0.157** | **0.014** | **[−0.692, −0.078]** |
| **Random Effect** | | Var | S.E. | | |
| Intercept | $\alpha_s$ | 1.168 | 0.573 | | |
| Posterior slope | $u_{s,p}$ | 5.560 | 3.286 | | |
| Anterior DMN slope | $u_{s,DMN}$ | 5.082 | 3.416 | | |
| N (observations) | | 4303 | | | |

**Table S4 Fixed and random effects from the main linear mixed-effects (LME) model predicting trial-level reaction times.** Unlike Table S2 (using trials 26–128), this analysis includes trials 2–128. Fixed effects are reported as regression coefficients (coef.) with corresponding standard errors (S.E.), *p*-values, and 95% confidence intervals. Random effects are reported as variance components (Var) for the subject-specific intercepts and slopes.

### References


1. Taulu, S. & Simola, J. Spatiotemporal signal space separation method for rejecting nearby interference in MEG measurements. *Phys. Med. Biol.* **51**, 1759 (2006).
2. Quinn, A. J., van Es, M. W. J., Gohil, C. & Woolrich, M. W. The osl-ephys Python package for the analysis of electrophysiological data. Zenodo https://doi.org/10.5281/zenodo.14008696 (2024).
3. Perrin, F., Pernier, J., Bertrand, O. & Echallier, J. F. Spherical splines for scalp potential and current density mapping. *Electroencephalography and Clinical Neurophysiology* **72**, 184–187 (1989).
4. Woolrich, M., Hunt, L., Groves, A. & Barnes, G. MEG beamforming using Bayesian PCA for adaptive data covariance matrix regularization. *NeuroImage* **57**, 1466–1479 (2011).
5. Colclough, G. L., Brookes, M. J., Smith, S. M. & Woolrich, M. W. A symmetric multivariate leakage correction for MEG connectomes. *NeuroImage* **117**, 439–448 (2015).
6. Vidaurre, D. *et al.* Discovering dynamic brain networks from big data in rest and task. *NeuroImage* **180**, 646–656 (2018).
7. Gohil, C. *et al.* Mixtures of large-scale dynamic functional brain network modes. *NeuroImage* **263**, 119595 (2022).
